# ENZYME-RESPONSIVE MICROPARTICLES FOR NEAR-VASCULAR WALL DELIVERY OF NANOPARTICLES

**DOI:** 10.64898/2026.12.05.771596

**Authors:** Oluwaseun D. Akanbi, Jonathan K. Lee, Omolola Eniola-Adefeso

## Abstract

Although interests in nanoparticle-based therapeutics for clinical applications continue to soar, there exists a major challenge that needs to be addressed to improve their delivery efficiency. While nanoparticles are advantageous for easy tissue penetration because of their small size, they tend to avoid the blood vessel wall, resulting in reduced tissue engagement. Here, we explore degradable microparticle-based carriers for delivering nanoparticles to dysfunctional vascular walls. These biocompatible hydrogel microparticles exhibited high selective binding affinity for inflamed endothelial cells, indicating their specificity for pathological vasculature. Also, controlled-release of nanoparticles from the microparticles was achieved in the presence of matrix metalloproteinase-2 (MMP-2). Overall, our results underscore enzyme-responsive microparticles as promising delivery systems for improving local nanoparticle delivery in inflammatory diseases where MMP-2 is overexpressed.

## 1. INTRODUCTION

Particle-based drug carriers are a promising drug delivery technology for the treatment of inflammatory diseases[1], [2], [3], [4]. These drug carriers are particularly of interest because unlike traditional drugs, their surfaces can be modified to recognize and bind to receptors that are overexpressed at diseased sites[5], [6]. Additionally, particle-based drug carriers are great for protecting fragile cargo which could otherwise be susceptible to degradation in the bloodstream[7], [8]. Nanoparticle formulations (≤ 200 nm) are often preferred due to their high surface-area-to-volume ratio which enhances their interfacial contact with cellular membranes, promoting their extravasation from vascular walls into the surrounding tissues[9], [10].

However, multiple studies have shown that nanoparticles can get entrapped within packed red blood cells that form the core of blood flow, limiting their ability to effectively localize to the blood vessel wall – a necessary precursor for vascular-target application[11], [12], [13], [14]. Consequently, only about 0.7% of free nanoparticles are reported to localize at target tissues following IV administration[15], [16], [17], [18]. Conversely, microparticles (≥ 1000 nm) show substantial margination to the vascular wall[12], [14]. However, unlike nanoparticles, microparticles do not readily undergo paracellular or transcellular transport from the vasculature to adjacent tissues due to size limitations[19], [20].

To address the challenges of both nanoparticle and microparticle delivery systems, this study explores the development of degradable microparticles that can transport nanoparticles directly to the vascular wall. Although prior work demonstrated that deformable hydrogel microparticles can effectively localize nanoparticles to the vascular wall, nanoparticle release was not explored because the microparticles used were non-degradable[11]. Biomaterial degradation in response to endogenous stimuli has been investigated as a promising way of delivering payload in many inflammatory conditions[21], [22], [23], [24]. Of particular interest is particle degradation by the enzymatic action of matrix metalloproteinases (MMP) which are upregulated in atherosclerotic plaques in cardiovascular diseases[25], [26], [27], [28]. MMP-2, belonging to the Gelatinase A family of MMPs, is present in elevated amounts within atherosclerotic lesions to promote extracellular matrix (ECM) breakdown during tissue remodeling as the disease progresses. Interestingly, elevated local expression of MMP-2 has also been reported for other inflammatory diseases such as cancer[29], [30], [31], [32], [33], [34], multiple sclerosis[35], [36], and Alzheimer’s Disease[37], [38].

However, there exists a gap in literature on the development of degradable microparticle-based nanodrug carriers in the optimal size window for vascular delivery – large enough to bind to the endothelium, yet small enough to prevent blockage of microscopic capillaries. Thus, we propose deformable hydrogel microspheres, approximately 2-µm in diameter, that can encapsulate nanoparticles and selectively respond to MMP-2 cues, as drug carriers. In this work, we demonstrated our ability to modify the surfaces of the microparticles with targeting ligands, improving their specificity to inflammatory sites. This study could pave the way for improved clinical outcomes in several disease treatments where nanoparticles are used, promoting efficacy and lowered side effects.

## 2. METHODS

### 2.1 PEGVS microparticle fabrication

The particles were formed by a Michael addition reaction of VPM-thiol (VPM-SH) and 4-armed polyethylene glycol vinyl sulfone (PEGVS). 20 kDa PEGVS (Jenkem Technologies, A7025-1) was dissolved in 0.3 M triethanolamine (TEA) (Sigma Aldrich, T58300); pH 9 at varying concentrations. For PEGVS microparticles loaded with polystyrene nanoparticles, 100-nm yellow-green polystyrene particles (PolySciences, 16662) were initially added to the TEA solution containing PEGVS. In a separate Eppendorf tube, thiol terminated MMP-2 sensitive VPM peptide, GCRDVPMSMRGGDRCG (GenScript, custom) was dissolved in 0.3 M TEA (pH 9) at an equimolar ratio of thiol to vinyl sulfone groups. To fluorescently label the PEGVS hydrogels, DyLight™ 550 Maleimide dye (ThermoFisher, 62290) prepared in N,N-Dimethyl formaldehyde (DMF; Sigma Aldrich, D4551) at 10 mg/mL was pre-reacted with the VPM peptide for 1 hour at room temperature. Next, the PEGVS and VPM solutions were combined in a 1:1 stoichiometric ratio of VS:SH to yield 20 μL of precursor solution, and vortexed for 3 to 5 seconds. Thereafter, the hydrogel precursor solution was quickly pipetted into an Eppendorf tube containing 1 mL paraffin oil (Sigma Aldrich, 76235) and 1 % surfactant – Span 80 (Sigma Aldrich, S6760) and Tween 80 (Sigma Aldrich, P1754) at a hydrophilic-lipophilic balance (HLB) of 5. This was then sonicated using a FB50 Fisher Scientific probe sonicator at 25-30 % intensity to form a water-in-oil emulsion. After about 20 seconds, the Eppendorf tube was placed on a rotator for at least 2 hours under foil to ensure completion of the polymerization reaction. Subsequently, the oil was aspirated after the particles were spun down at 20 000 rpm for 5 minutes. Residual oil remaining in the particle pellets was removed by washing the particles with 1% Pluronic F-68 (Gibco, 24040032) containing 5 mM calcium chloride (Sigma Aldrich, C3306) and 50 μM zinc chloride (Sigma Aldrich, 208086), thrice. Finally, the particles were filtered through a 2 μm syringe filter tip (Agilent, 17-4100) and spun down at 1500 rcf for 5 minutes to remove smaller particles.

### 2.2 Human blood collection and treatment

Blood was collected from healthy human donors via venipuncture utilizing citrate (acetate-citrate-dextrose, ACD) as the anticoagulant. This was carried out in accordance with a protocol approved by the University of Michigan Internal Review Board and in line with standards of the Helsinki Declaration[39]. Blood samples were either used as is (whole blood) in flow assays or subjected to high-speed centrifugation to isolate red blood cells (RBCs). After separation from other blood components, RBCs were resuspended in a buffer consisting of PBS and 1 % bovine serum albumin.

### 2.3 Cell culture

Human umbilical vein endothelial cells (HUVEC) were isolated from fresh umbilical cords using a collagenase perfusion method as previously described[40]. The umbilical cords were obtained from Mott Children’s Hospital (Ann Arbor, MI) following a human transfer protocol approved by the Medical School Internal Review Board (IRB-MED). After isolation, the cells were cultured on 1 % gelatin-coated T-75 flasks in M199 medium (Gibco, 11150059) supplemented with 10 % fetal bovine serum (HyClone, SH3091003HI), 10 % bovine calf serum (HyClone, SH30073.03), 1 % 250 µg/mL Amphotericin B fungizone (Gibco, 15290-018), 1 % 5,000 U/mL penicillin/5,000 µg/mL streptomycin (Gibco15070-063), 1 % 200 mM L-glutamine (HyClone, SH30034.02), 1 % 10 mg/mL heparin (ACROS Organics, AC411210010), 1 % 1 M HEPES buffer (Gibco, 15630080) and 50 µg/mL endothelial cell growth supplement (Corning, 356006) at 37 and 5 % CO_2_. Culture medium was replaced every other day, and subcultures were obtained by 0.25 % trypsin-EDTA (Gibco, 25200056) treatment at a split ratio of 1:3. All cells were used after two to five passages.

### 2.4 Conditioned medium preparation

HUVEC was seeded on 1 % gelatin-coated T-300 flasks (Millipore Sigma, FB012941) in complete M199 medium as described above. After reaching confluency, the cells were gently washed with warm PBS **-**/**-** twice and were activated as follows: 32 mL of M199 medium (Gibco, 11043023) containing 10 ng/mL interleukin-1β (IL-1β) (Fitzgerald, 30R-AI003) was added to each T-300 flask and placed in an incubator at 37 □ and 5 % CO_2_ for 24 hours. Here, the M199 medium was enriched with supplements as described above, excluding L-Glutamine. Subsequently, the conditioned medium was collected from the cells and passed through a 0.2 μm bottle-top filter (ThermoFisher Nalgene^TM^, 974109) to remove cellular debris. Thereafter, the filtrate was concentrated with 15 mL Amicon Ultra centrifugal filters, 30 kDa molecular weight cut off (Millipore Sigma, UFC903008) at 4000 rpm for 35 minutes. The concentrated samples were either used immediately or stored at -80 □.

### 2.5 MMP-2 purification from conditioned medium

MMP-2 enzymes present in the concentrated conditioned medium were isolated using gelatin beads cross-linked with 4 % agarose (Sigma, G5384), prior to zymography analysis. Briefly, 300 µL of the bead suspension was spun down at 2000 × g, 4 °C for 2 minutes, and the supernatant was then aspirated. Next, the concentrated gelatin beads were washed with 1 mL of ice-cold phosphate-buffered saline (PBS **-**/**-**; pH 7.4, Thermo Scientific, 10010023) three times at 2000 × g, 4 °C for 2 minutes each time. The beads were subsequently resuspended in 320 µL of ice-cold PBS **-**/**-** and 40 µL of the bead solution was aliquoted into 0.5 mL microcentrifuge tubes. Afterwards, 15 µL of the concentrated conditioned medium, PBS **-**/**-** or standard 2 nM recombinant active MMP-2 (Millipore Sigma, SAE0175) was added to the tubes in triplicate. The tubes were incubated at 4 °C for 1.5 hours with shaking on an orbital shaker (ONiLAB, SKO180S). The samples were then spun down at 2000 × g, 4 °C for 2 minutes and the supernatant aspirated. The beads were subsequently washed in 500 µL PBS, resuspended in 40 µL of PBS and kept on ice for zymography analysis.

### 2.6 Gelatin zymography

The gelatinolytic activity of MMP-2 present in the conditioned medium post-concentration was measured using gelatin zymography. Briefly, gel loading samples were prepared by adding 10 μL of 5X non-reducing sample buffer (Thermo Scientific, 39001) to the prepared bead suspension (40 μL) as described above to elute the bound MMP-2 enzymes. The tubes were then spun down at 2000 × g, 4 °C for 2 minutes, and the supernatants were tested for MMP-2 presence with Zymography. Next, 20 μL of each sample was gently pipetted into the wells of a Novex^TM^ 10 % sodium dodecyl Sulfate–polyacrylamide gel electrophoresis (SDS-PAGE) gel containing 1 mg/mL gelatin (Thermo Scientific, ZY00100BOX). 10 μL of a molecular weight marker (Bio-Rad, 1610374) was used to confirm molecular weight. Afterwards, 150 V was applied to the gel in an electrophoresis tank (Life Technologies, A25977), using a 90 W PowerEase^TM^ power supply until the bands reached the bottom of the gel. Afterwards, the gel was rinsed in DI water and incubated in Novex^TM^ renaturing buffer (Thermo Scientific, LC2670) on a rotator for 15 mins at room temperature to remove residual SDS. This incubation step was repeated for another 15 mins after discarding the old solution. Next, the gel was incubated in Novex^TM^ developing buffer (Thermo Scientific, LC2671) on a rotator. After 30 mins, the spent buffer was replaced with fresh developing buffer. Subsequently, the gel was incubated at 37 °C under foil for 18 hours to ensure optimal enzyme activity. The gels were then stained with SimplyBlue^TM^ Coomassie blue (Thermo Scientific, LC6065) for 1 hour and destained in 40 % (v/v) methanol/10 % (v/v) acetic acid/50 % (v/v) deionized water for 5 mins. MMP-2 activity for gelatin cleavage was indicated by clear bands against a dark background in the gel, and the gels were visualized using a Bio-Rad Gel DOC^TM^ EZ Imager.

### 2.7 PEGVS microparticle degradation

PEGVS particles (5 x 10^7^ particles/mL) were degraded with either commercially available MMP-2 enzymes or concentrated conditioned medium. For degradation with MMP-2, PEGVS particles washed with hexanes and 0.05 % Brij were transferred into tubes in triplicates. 500 μL of 20 nM MMP-2 enzymes prepared in 0.05 % Brij was then added to each tube. No enzyme was added to the particles representing the control group. The particles were then spun down at 20 000 rpm for 5 minutes and 10 μL of the supernatant from each sample was carefully transferred into labelled 0.5 mL microcentrifuge tubes for time point 0 hr. Afterwards, the PEGVS particles were resuspended by sonication and placed on an end-to-end rotator at 37 □. At the other specified time points, the particles were pelleted at 20 000 rpm for 5 minutes before 10 μL of the supernatant was collected and transferred to corresponding 0.5 mL microcentrifuge tubes. A serial dilution of VPM peptide in 0.05 % Brij was also made and 10 μL of each concentration was transferred into labelled microcentrifuge tubes. After taking the last set of degradation samples, 40 μL of 3 mg fluorescamine (Thermo Scientific, 191675000) per mL of dimethyl sulfoxide (DMSO; Thermo Scientific, BP2311) was added to each microcentrifuge tube. The resulting 50 μL solution for each sample was transferred to a black 96-well plate and placed on a shaker at 37 □ for 30 minutes. The fluorescence of the samples was then measured at ex/em of 365/470nm. Thereafter, the amount of VPM peptide released was determined using the generated calibration curve.

For degradation with concentrated conditioned/cell culture medium, PEGVS particles were washed with and pre-swelled in 1 % Pluronic F-68 during fabrication. The particles were aliquoted into labelled Eppendorf tubes corresponding to each degradation time point (in triplicates) and washed with 1 mL of DI water. The particles were then centrifuged at 20 000 rpm for 5 minutes, and the supernatant discarded. 500 μL of the concentrated medium was added to each tube, and the particles resuspended via sonication. 500 μL of PBS **-**/**-** was added to the control groups instead. At the specified time points, samples in the appropriate tubes were centrifuged at 20000 rpm for 5 minutes to pellet the particles, and the supernatant was carefully pipetted and transferred into new Eppendorf tubes. The released polystyrene nanoparticles in the supernatant were then collected at the bottom of the tubes upon centrifugation at 20000 rpm for 50 mins. The particles were resuspended in 1mL of deionized water and the centrifugation step was repeated. Afterwards, the polystyrene nanoparticles were resuspended in 200 μL of deionized water and transferred to a 96-well plate. Finally, degradation was quantified by measuring the samples’ fluorescence at ex/em 441/485 nm on a BioTek Synergy H1 plate reader. Known concentrations of polystyrene nanoparticles in DI water (number/200 μL) were also analyzed on the same plate to generate a standard calibration curve of MFI against polystyrene concentration. The MFIs of the samples were then converted to number of particles using the calibration curve.

### 2.8 PEG-VS ligand conjugation

Avidin conjugation to PEGVS particles was carried out using a Michael addition reaction of PEGVS and thiolated avidin. Here, 2 x 10^8^ PEGVS particles (2 μm) were added to 1 mL of 2 mg/mL avidin-thiol (ProteinMods, AVT) in 0.3 M TEA, pH 9. The particle suspension was placed on a rotator overnight. After washing, the particles were conjugated with biotin-PE (Invitrogen, P811) and analyzed for avidin coupling using an Attune NxT Focusing flow cytometer (Life Technologies, Waltham, MA). Additionally, avidin-coated PEGVS particles were conjugated with a saturating amount of biotinylated aICAM-1 (R&D Systems, BBA9), and Alexa Fluor 647 Donkey Anti-Sheep IgG (H+L) (Jackson Immuno, 713605003) before subsequent assessment of aICAM-1 conjugation via flow cytometry.

### 2.9 Particle binding assays

Localization assays were performed using parallel plate flow chambers (PPFC). HUVEC was seeded onto 30 mm glass coverslips (Warner Instruments, 641499) pretreated with glutaraldehyde-crosslinked gelatin. The HUVEC was then allowed to grow to confluency at 37 °C and 5 % CO_2_. To induce inflammation, the cells were activated by incubation with IL-1β for 24 hours. Following this, 5 x 10^7^ composite PEGVS microparticles previously conjugated with anti-ICAM-1 and resuspended in whole blood were flowed over the cells for 5 minutes. The shear rate through the PPFC was achieved by controlling the flow rate via a programmable syringe pump (KD Scientific; Holliston, MA) with the following equation:

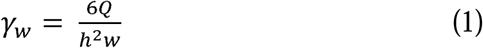

Where *γ_w_* is the wall shear rate, *Q* is the volumetric flow rate (mL/sec), □is the channel height (0.0127 cm) and *w* is the channel width (0.25 cm).

Once the particle mixture was over the HUVEC monolayer, the cells rinsed with flow buffer (1 % bovine serum albumin in PBS **-**/**-**) to remove unbound particles. During the rinse step, fluorescent images of adherent particles were taken quickly using a Nikon Eclipse Ti camera. Particle binding was quantified as the average number of adherent particles per area occupied by HUVEC in our setup, i.e., 0.36 mm^2^.

### 2.10 Particle adhesion-degradation assay

For static degradation of PEGVS particles after binding to cells, HUVEC was cultured onto glass bottom dishes (ThermoFisher, 12567401) that were initially treated with gelatin and glutaraldehyde. After reaching confluency, the cells were inflamed with 1 ng/mL IL-1β in complete M199 medium. After 24-hour activation, the cells were exposed to 5 x 10^7^ particles/mL coated with a saturating amount of anti-ICAM-1 for 5 mins. The particle suspension was then aspirated, and the cells washed with 1 % bovine serum albumin in PBS three times. MMP-2 degradation medium obtained as described above was added to the cells containing adherent particles and allowed to incubate for 3 hours at 37 °C and 5% CO_2_.

For shear conditions, HUVEC was seeded in μ-Slide I Luer channels (Ibidi, 80176) pre-treated with gelatin. Confluent HUVEC was then activated with 1 ng/mL IL-1β for 24 hours. Next, anti-ICAMI-conjugated composite PEGVS microparticles were mixed with reconstituted RBCs (5 x 10^7^ particles/mL) and perfused over the HUVEC monolayer in a laminar flow profile for 5 minutes at a shear rate of 200 s^−1^. The shear rate through the microchannel was determined from equation (1), with a channel height of 0.04 cm and width of 0.5 cm. Flow was then paused for 5 minutes, and the cells rinsed with flow buffer to remove unbound particles afterwards. Subsequently, continuous flow was simulated by perfusing either conditioned medium (degradation medium) or flow buffer (control) back and forth in the microchannel for 3 hours using a syringe pump. The syringe reservoir on the pump was heated using a space heater (Amazon, B074MX8VN5) and regulated at 37 °C with a thermostat, (Inkbird, B01HXM5UAC) during particle degradation.

### 2.11 Immunostaining

HUVEC was stained with 2 µg/mL CellMask™ deep red plasma membrane (ThermoFisher, C10046) for 5 minutes at 37 □. Afterwards, the cells were washed with ice-cold PBS -/- containing 1% bovine serum and fixed in 4% paraformaldehyde for 20 min at 4 °C. After washing, nucleus staining was performed using 1 μg/mL 4′,6-diamidino-2-phenylindole (DAPI; ThermoFisher, 62248) for 5 minutes at room temperature, and immunofluorescence of the cells was preserved with mounting medium (Ibidi, 50001). Images were acquired with a Nikon Yokogawa CSU-W1 SoRa confocal microscope.

### 2.12 Cell viability assay

The viability of HUVEC after exposure to PEGVS hydrogels and concentrated conditioned medium was assessed with a LIVE/DEAD kit (ThermoFisher, L3224). Here, HUVEC was cultured on a black glass bottom 24-well plate that was pre-treated with glutaraldehyde-crosslinked gelatin and grown to confluency in complete M199 medium. After 24 hours, the medium was aspirated and the cells washed with warm PBS **-**/**-** thrice. Thereafter, the cells were incubated with 500 µL of 5 x 10^7^ PEGVS particles in complete medium or in concentrated conditioned medium at 37□ and 5 % CO_2_. Positive and negative control groups consisting of complete medium and ice-cold 70% ethanol (15 mins treatment), respectively, were also present. After 4 hours, the LIVE/DEAD solution comprising 0.4 μM Calcein AM and 1.6 µM ethidium homodimer-l (EthD-1) was prepared in warm PBS (**+**/**+**). Additionally, individual calcein AM and EthD-1 solutions were also prepared. Afterwards, the treatment medium was aspirated from cells, and the cells were washed three times with PBS **-**/**-**. Next, 500 µL of the freshly prepared Calcein/EthD-1 solution was added to the wells containing the treatment and control groups. Furthermore, the separate Calcein AM and EthD-1 solutions were added to cells that did not receive any treatments to obtain background signal, F_max_ and F_min_, respectively. The well plate was then covered with foil and the cells were allowed to sit at room temperature. After 20 minutes, the fluorescence of the cells was measured on a plate reader at 495/530 nm. The cell viability was then calculated by subtracting the fluorescence of the negative control from those of the samples and dividing the result by the difference between F_max_ and F_min_.

### 2.13 Rheological analysis

Briefly, PEGVS solution and VPM peptide solution in 0.3M TEA, pH 9, were prepared in separate Eppendorf tubes. Next, PEGVS was mixed with VPM in equal stoichiometric ratio and vortexed for 5 seconds. Afterwards, 100 μL of the PEGVS-VPM mixture was swiftly pipetted between two hydrophobic glass slides, spaced 1 mm apart to form hydrogels slabs. Hydrogel crosslinking was allowed to occur at room temperature for at least 1 hour. Next, the hydrogel slabs were swollen in PBS for at least 24 hours before further rheometry analysis was conducted.

To determine the Young’s modulus of PEGVS-VPM hydrogels, individual swollen hydrogel slabs were carefully placed on the stage of a DHR3 Rheometer (TA Instruments). The temperature of the stage was kept constant at 37 °C, and an 8-mm plate geometry was used for analysis. For each measurement was, the normal force was kept at 0.5 N, and a time sweep was performed using a 1% strain and an angular frequency of 1 rad/s. This yielded storage modulus values that were employed in the calculation of Young’s modulus using the following equation:

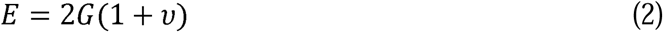

where *E* is the Young’s modulus of the material, *G* is its storage modulus, and *v* is its Poisson’s ratio. Poisson’s ratio of 0.5 was assumed, as for elastic materials[41].

### 2.14 Swelling Behavior of hydrogels

PEGVS hydrogel slabs were fabricated as described above. Afterwards, the slabs were allowed to swell in PBS for 36 hours to achieve equilibrium swelling. The swollen samples were weighed and dried in a Labconco FreeZone 2.5 lyophilizer for 18 hours. Afterwards, the samples were re-weighed. The equilibrium swelling ratio (*Qm*) of the hydrogel was eventually calculated using equation 3.

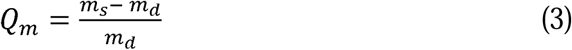

Where m_s_ is the mass of the swollen samples and m_d_ is mass of the dried hydrogel.

### 2.15 Particle imaging

For scanning electron microscopy (SEM) imaging, particles were washed in deionized water three times before they were dried on a glass slide mounted on a SEM stub. After drying, the particles were coated with gold on an EMAL Denton Desk II sputter Coater, and imaged using an EMAL JEOL JSM-7800FLV SEM. The average sizes of the particles were determined after counting 100 individual particles from pooled samples on ImageJ.

### 2.16 Statistical analysis

Statistics were performed on OriginPro with one-way analysis of variance (ANOVA) to determine significance. Each data point was replicated in at least triplicates, where the error bars represent standard deviation. The p values were obtained with a one-way ANOVA with Fisher’s LSD posttest.

## 3. RESULTS

### 3.1 Fabrication and characterization of PEGVS hydrogel microparticles

Degradable polyethylene glycol vinyl sulfone (PEGVS) microparticles were fabricated without cargo by crosslinking PEGVS with an MMP-sensitive VPM peptide (GCRDVPMSMRGGDRCG; **Figure 1A**) via thiol-Michael addition. The reaction used a 1:1 molar ratio of thiol to vinyl sulfone groups in the presence of triethanolamine (TEA). The reactants were rapidly crosslinked under basic conditions in water-in-oil emulsion to yield microparticles (**Figure 1B**). To vary the hydrogel crosslinking density, we adjusted PEGVS and VPM concentrations while maintaining the 1:1 functional group ratio, to producing deformable 20%, 30%, and 40% PEGVS hydrogel microparticles, as shown in **Figure 2A-C**. Below 20% PEGVS, insufficient crosslinking resulted in a very low particle yield. Above 40% PEGVS, VPM solubility in the TEA solution limited hydrogel polymerization. The mean diameter of the resulting PEGVS hydrogel microparticles was 2.3 ± 0.5 µm.

**Figure 1.**
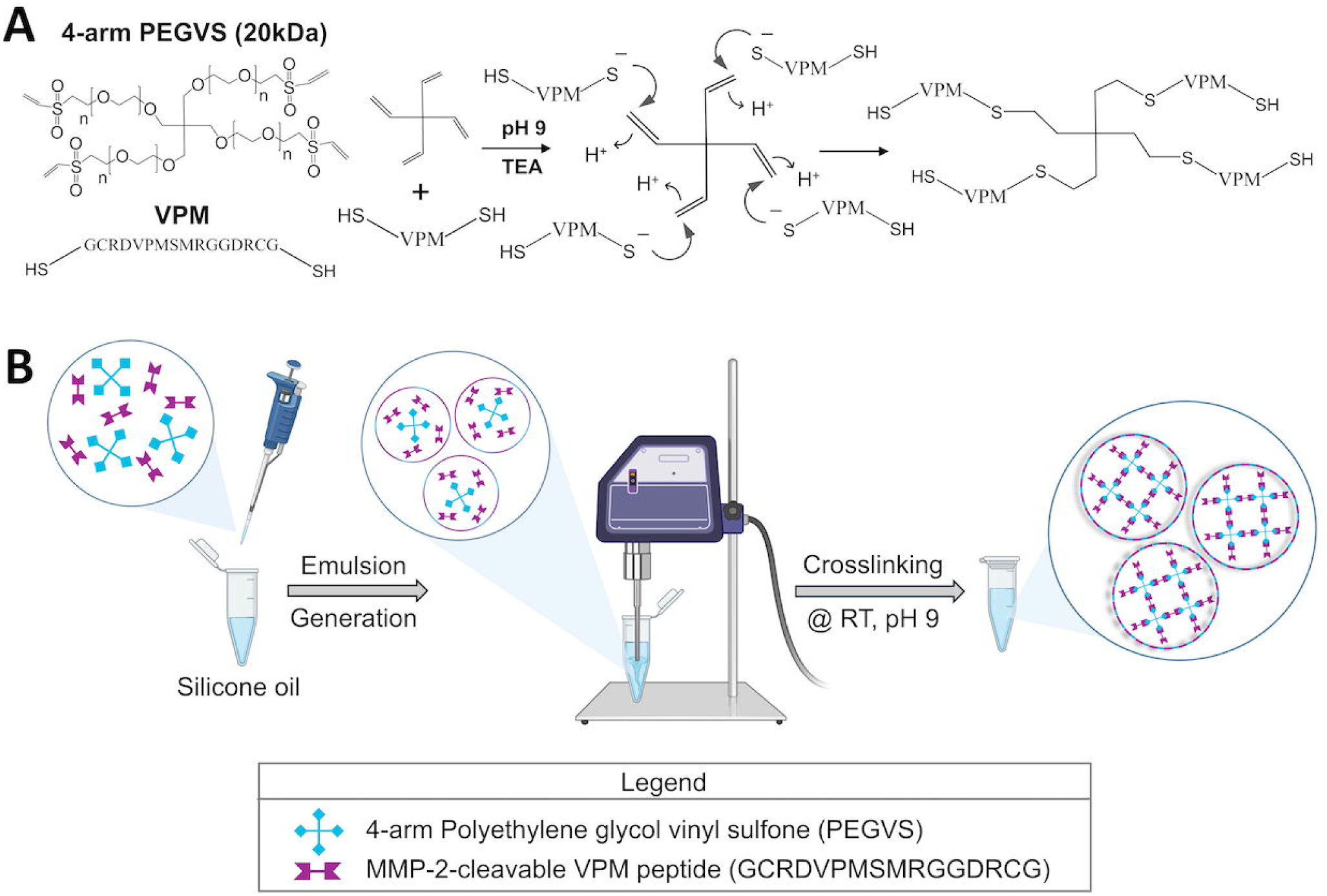
– PEGVS Particle Fabrication Scheme. (**A**) Michael-type Addition crosslinking of PEGVS and VPM in the presence of triethanolamine (TEA) at pH 9. (**B**) Water-in-oil emulsion fabrication process for producing PEGVS hydrogels.

**Figure 2.**
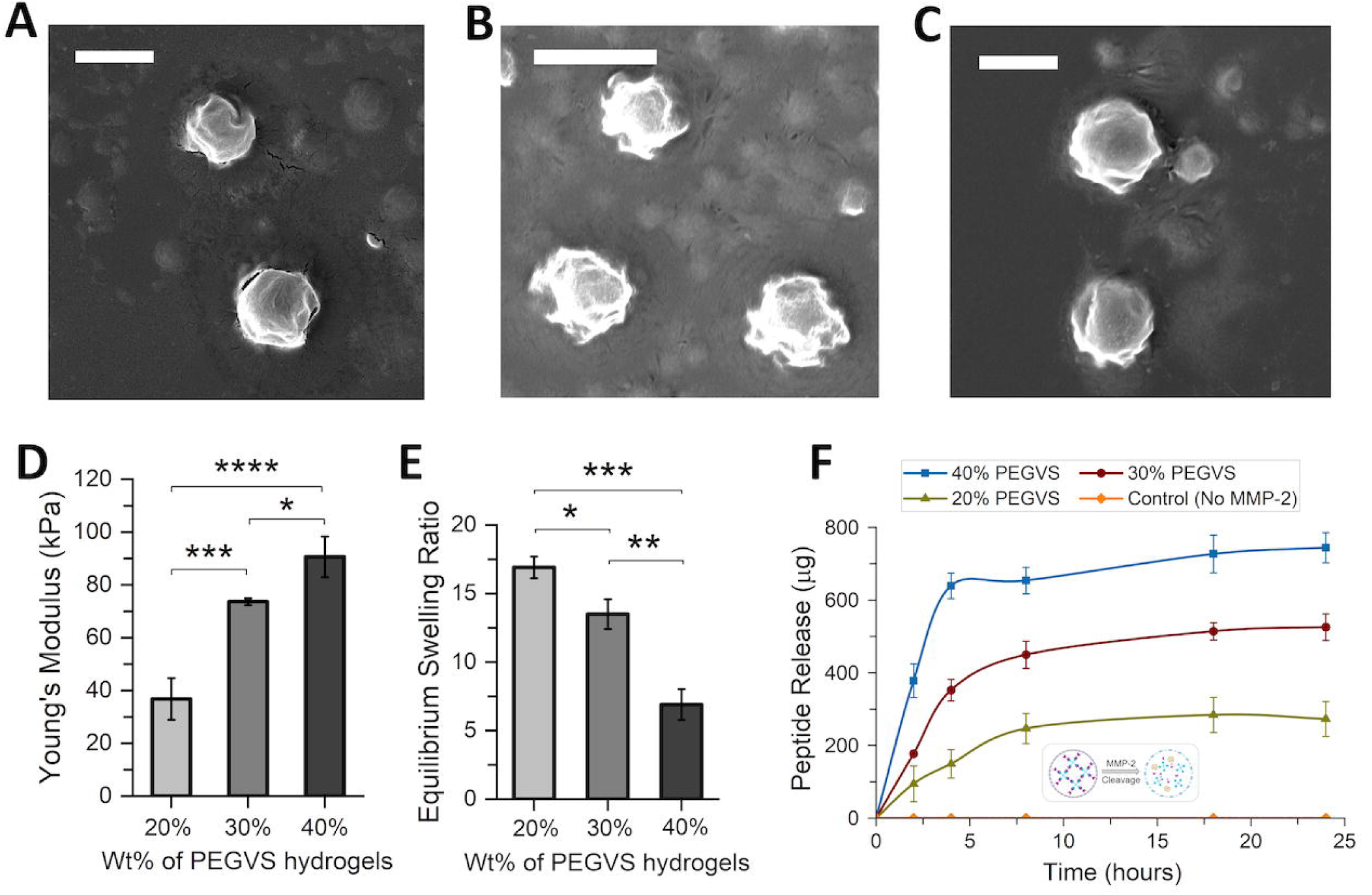
– Characterization of PEGVS Microparticles. Representative scanning electron microscopy (SEM) images of (**A**) 20% PEGVS particles (**B**) 30% PEGVS particles and (**C**) 40% PEGVS particles. (**D**) The effect of hydrogel weight composition on PEGVS’ Young’s modulus. (**E**) The equilibrium swelling ratio of PEGVS hydrogels after incubation in PBS for 24 hours. (**F**) Degradation profile of PEGVS microparticles in the presence of 20 nM MMP-2 at 37 □ to release crosslinked VPM peptide. Insert F – Schematic of PEGVS microparticle degradation in the presence of MMP-2. N = 3 technical replicates, where (*) indicates p < 0.05, (**) indicates p < 0.01, (***) indicates p < 0.001, and (****) indicates p < 0.0001. The p values were determined using a one-way analysis of variance (ANOVA) with Fisher’s LSD posttest. Error bars represent standard deviation.

Bulk rheometry showed that the Young’s moduli of the 20%, 30%, and 40% PEGVS hydrogels were 36.8 kPa, 73.7 kPa, and 90.6 kPa, respectively (**Figure 2D**). This increase in Young’s modulus with higher PEGVS concentration was accompanied by a decrease in the equilibrium swelling ratio from 16.9 for 20% PEGVS to 13.5 for 30% PEGVS and 6.9 for 40% PEGVS (**Figure 2E**). Higher crosslinking density is expected to reduce mesh size and elasticity in the hydrogel networks, thereby limiting fluid uptake[42], [43]. Particle zeta potentials were of the same order of magnitude across crosslinking densities (**Figure S.1A-C**). **Figure 2F** shows that MMP-2 cleavage of the VPM crosslinks led to PEGVS microparticle degradation, with degradation dependent on concentration and time.

### 3.2 Nanoparticle loading of PEGVS microparticles

Upon successful fabrication of degradable PEGVS hydrogels, we investigated whether they could encapsulate polymeric nanoparticles. We selected the 30% PEGVS formulation for the remainder of the study because its particle yield was the same or exceeded that of other formulations, and its stiffness fell within the range previously investigated for deformable particle margination to the endothelium[11], [44]. We used 100-nm polystyrene spheres as model nanoparticles and added them to the hydrogel precursor solution to form nanoparticle-loaded PEGVS microparticles.

Confocal fluorescent images of the resulting particles are shown in **Figure 3A**. In the top panel, empty PEGVS microparticles appear in red and had no green nanoparticle signal. In the bottom panel, the green nanoparticle signal colocalized with the red PEGVS signal, consistent with nanoparticle encapsulation. Flow cytometry detected nanoparticle fluorescence in the composite PEGVS microparticles, but not in the blank PEGVS microparticles (**Figure S2.A**). SEM images of empty PEGVS microparticles showed an overall flat surface with a wrinkled texture, typical of a deformable hydrogel (**Figure 3B**). Small protrusion appeared on the microparticle surfaces after nanoparticle loading (**Figure 3C**), consistent with nanoparticle incorporation. The composite PEGVS microparticles had an estimated average load of 25 nanoparticles per microparticle, as determined using a fluorescence-based assay on a plate reader (**Figure S2.B-C)**. Nanoparticle-loaded and empty PEGVS microparticles had similar diameters. The mean diameter was 2.2 ± 0.7 µm for loaded microparticles and 2.4 ± 0.5 µm for the empty microparticles. The hydrogel’s Young’s modulus increased slightly from 73.6 kPa for empty hydrogels to 80.8 kPa for nanoparticle-loaded hydrogels (**Figure 3D)**. This increase in stiffness likely reflects incorporation of rigid polystyrene nanoparticles [45].

**Figure 3.**
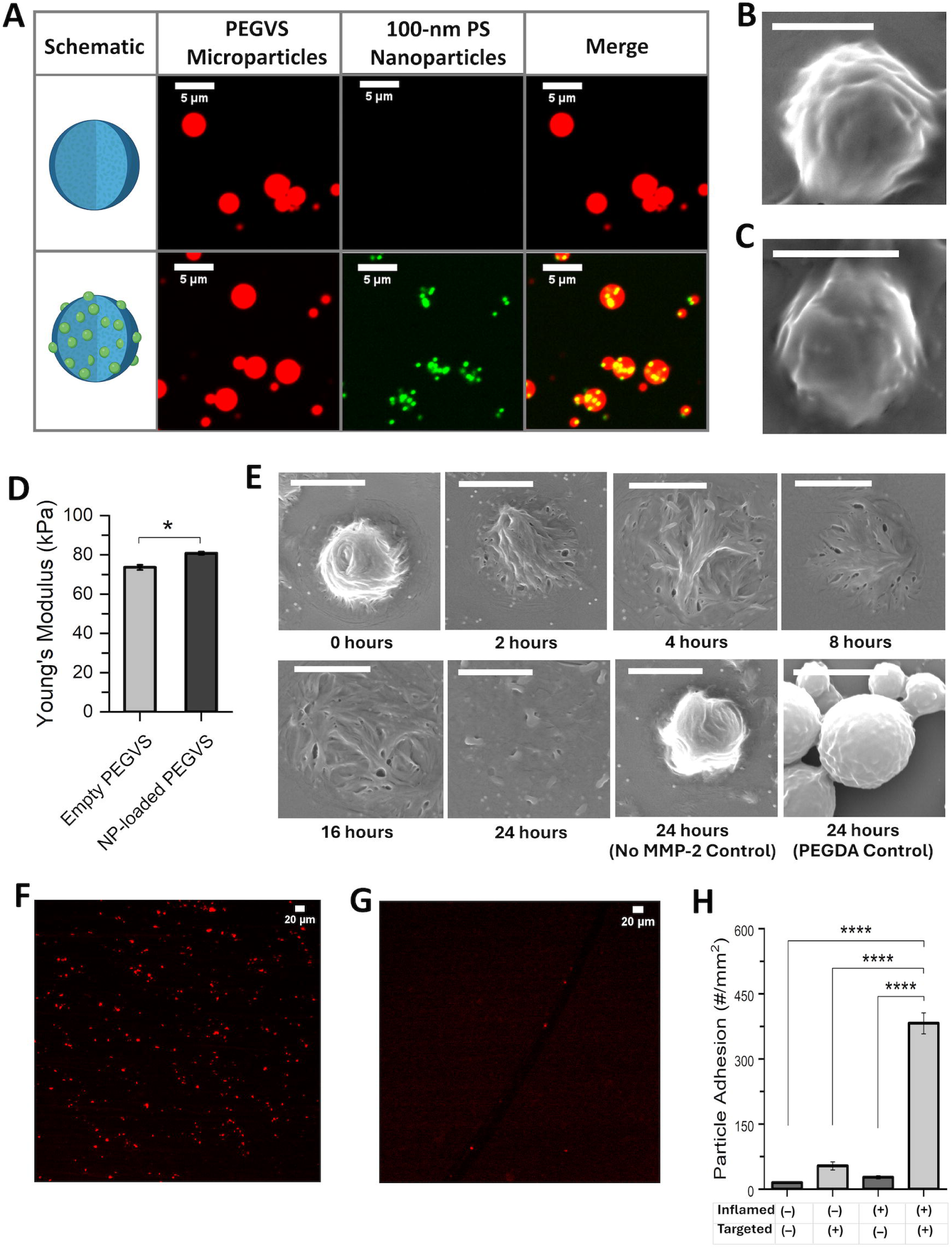
– Characterization of 30% PEGVS Microparticles (MP) loaded with Nanoparticles (NP). (**A**) Schematic and representative confocal microscopy images of **top** – blank PEGVS hydrogel microparticles, and **bottom** – PEGVS MP loaded with 100nm carboxylated polystyrene (PS) NPs. In each case, the first two images were merged to show colocalization of the hydrogel MPs and NPs. PEGVS hydrogels were labelled with Dylight 550 dye (red), and polystyrene nanoparticles with FITC (green). Representative SEM images of: (**B**) A blank PEGVS hydrogel MP and (**C**) a NP-loaded PEGVS hydrogel MP. (**D**) Bulk Young’s modulus of PEGVS hydrogels before and after NP loading. (**E**) SEM images of composite PEGVS particles at different time points during degradation in 20 nM MMP-2 at 37 □. Scale bar is 2 µm. Representative images of activated HUVEC exposed to (**F**) targeted composite PEGVS particles (in red) and (**G**) untargeted composite PEGVS particles in flow. (**H**) Adhesion of Composite PEGVS to HUVEC under different conditions. N = 3 technical replicates where (*) indicates p < 0.05 and (****) indicates p < 0.0001. The p values were determined using one-way ANOVA with Fisher’s LSD posttest. Error bars represent standard deviation.

Importantly, nanoparticle-loaded PEGVS microparticles showed similar sensitivity to MMP-2 as the empty microparticles (**Figure S2.D**). When incubated with 20 nM MMP-2 at 37 □, nanoparticle-loaded PEGVS microparticles visibly decreased in size within 2 hours (**Figure 3E**). After 24 hours, no intact microparticles were visible, consistent with complete degradation. This time-dependent hydrogel cleavage was consistent with the degradation profile in **Figure 2F**. Conversely, in the absence of MMP-2, PEGVS microparticles showed no visible degradation over 24 hours. As a second control, polyethylene glycol diacrylate (PEGDA) particles, fabricated without the VPM peptide[44], remained intact throughout the experiment when incubated with MMP-2 under the same conditions. Together, these controls support MMP-2 cleavage of the VPM crosslinks as the mechanism of PEGVS microparticles degradation under the conditions tested.

### 3.3 Exploring composite PEGVS microparticles as targeted particles

Next, we sought to investigate the targeting capabilities of the nanoparticle-loaded PEGVS microparticles. Here, thiolated avidin was initially coupled to the surface of PEGVS microparticles via a thiol-ene click chemistry. As shown in **Figure S3.A**, the fluorescence peak of avidin-conjugated microparticles shifted to the right relative to unreacted control, consistent with avidin coupling. We then attached a biotinylated antibody against human intercellular adhesion molecule-1 (aICAM-1) to the surface-bound avidin to enable binding to ICAM-1 expressed on inflamed endothelial cells. **Figure S3.B** shows a shift in fluorescence peak after aICAM-1 coupling, consistent with antibody attachment to microparticle surface. After aICAM-1 coupling, the zeta potential of the composite particles decreased from 24 ± 4.5 mV to – 21 ± 8 mV.

We utilized an in vitro flow chamber assay to assess the adhesion of aICAM-1-coated PEGVS microparticles, pre-loaded with nanoparticles, to a monolayer of human vein endothelial cells (HUVEC) with or without interleukin-1 beta (IL-1β) activation. Blood containing targeted composite microparticles was perfused over activated or nonactivated HUVEC monolayer for 5 minutes at a wall shear rate (WSR) of 200 s^-1^, representative of flow conditions in human arteries. As shown in **Figure 3F**, significantly more aICAM-1-coated composite microparticles bound activated HUVECs than the uncoated composite microparticles (**Figure 3G-H**). Targeted composite microparticles also adhered to non-activated HUVECs, consistent with basal ICAM-1 expression[46], [47], as shown in **Figure 3H**. Adhesion of targeted composite microparticles was 7.3-fold higher on activated HUVECs than nonactivated HUVECs. We also evaluated adhesion at higher shear rates of 500 s^-1^ and 1000 s^-1^, corresponding to WSRs in arterioles and capillaries, respectively. As shown in **Figure S3.C**, aICAM-1-coated, nanoparticle-loaded microparticles adhered to activated HUVECs at a significantly higher level than untargeted particles at all shear rates tested.

### 3.4 In vitro degradation of composite PEGVS microparticles

Next, we sought to determine if the degradable hydrogels loaded with nanoparticles can degrade and release their nanoparticles under physiologically relevant conditions. To do this, we optimized HUVECs to produce MMP-2 (see methods) and established its enzymatic activity for microparticle degradation (**Figure S4.A-B**). Thereafter, an initial assay to assess the biocompatibility of the degradation system was carried out. Here, healthy HUVEC was exposed to the composite hydrogel microparticles and MMP-2-rich conditioned medium for 4 hours. We confirmed that neither the medium nor the hydrogels had any cytotoxic effect on the cells, as shown in **Figure S4.C**. Conversely, total HUVEC death was observed in the presence of 70% ethanol (negative control). To visually inspect cell viability, confocal images of the treated cells stained with Calcein AM and Ethd-1 were taken. As shown in **Figure S4.D**, HUVEC that was incubated with PEGVS microparticles alone or in addition to the degradation medium had comparable Calcein AM and Ethd-1 signals to the positive control (culture medium treatment), validating our results.

Starting with a simplified static model (**Figure 4A)**, targeted nanoparticle-loaded PEGVS microparticles were allowed to bind to IL-1β-activated HUVECs, after which either the optimized degradation medium or complete M199 medium (control) was added to the culture dish. Microparticles remained intact after 3 hours in the control medium assay (**Figure 4B**). In MMP-2-rich medium, green nanoparticles fluorescence was visible on the underlying HUVEC, independent of the red fluorescence of the parent microparticles (**Figure 4C**), consistent with composite microparticles undergoing degradation to release their nanoparticle payload.

**Figure 4.**
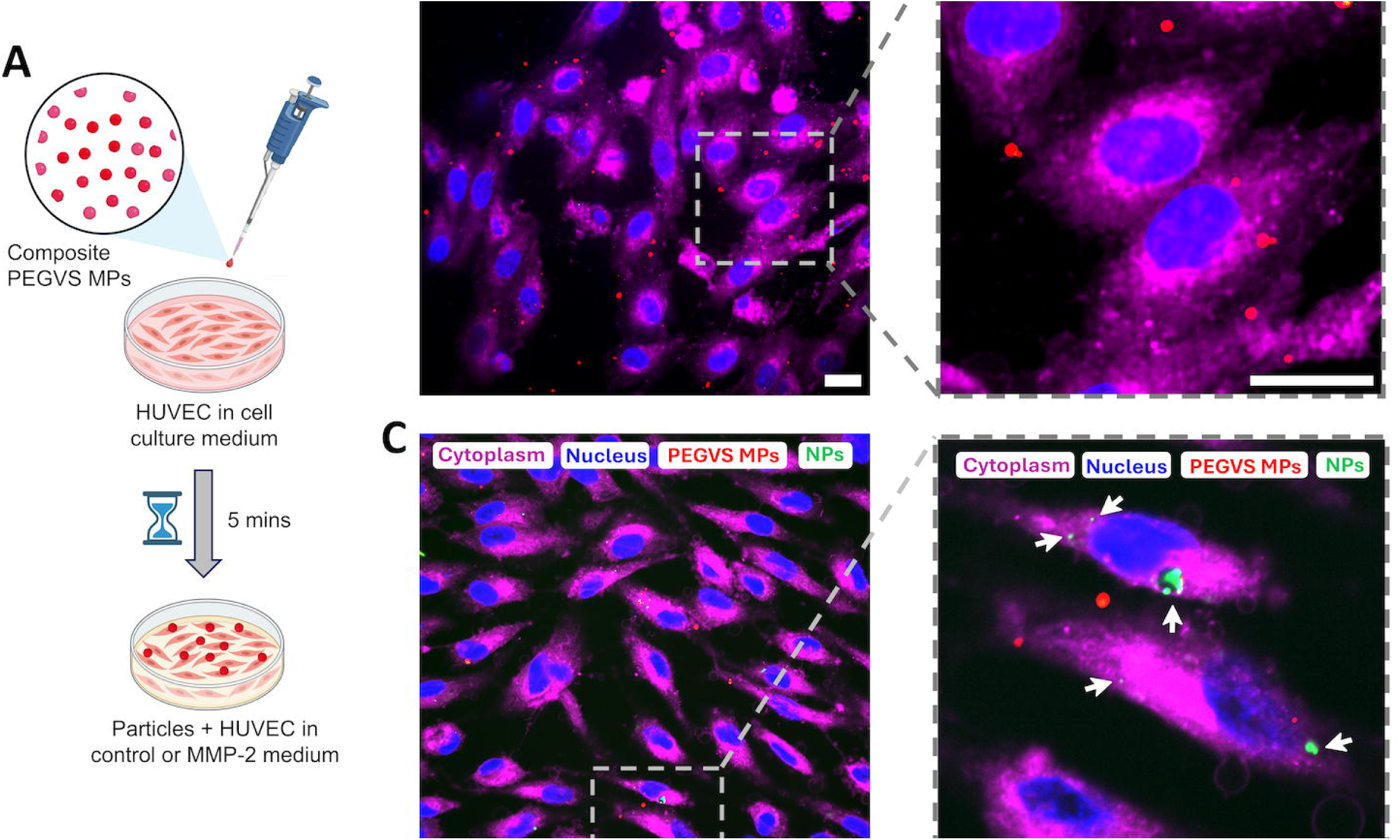
– MMP-2 Cleavage of composite PEGVS microparticles in static HUVEC conditions. (**A**) Schematic of the experimental setup. Confocal images of activated HUVEC that received aICAM-1-targeted composite PEGVS and incubated for 3 hours in (**B**) cell culture media, and (**C**) MMP-2 degradation media. PEGVS particles were labelled with DyLight 550 (red), polystyrene nanoparticles with FITC (green), HUVEC with Cell Mask deep red membrane stain (magenta), and the cell nuclei with DAPI (blue). Released nanoparticles are highlighted with white arrows. Scale bar is 20 µm.

To assess whether nanoparticles released from degrading microparticles can attach to the underlying HUVECs, we quantified the nanoparticles in the supernatant recovered from the static assay after a 3-hour microparticle degradation either in the presence or absence of HUVEC. As shown in **Figure S5.A**, 24.7 x 10^6^ nanoparticles were recovered from the supernatant when degradation occurred in the absence of cells. When HUVECs were present, 9.9 x 10^6^ nanoparticles were recovered (**Figure S5.B**). This 60% reduction in supernatant nanoparticle recovery is consistent with the association of released nanoparticles with HUVECs.

Next, we used a parallel-plate flow chamber with alternating forward and reverse flow in a closed loop to model microparticle degradation under vascular flow. COMSOL simulations (**Movie S1**) indicate that flow over the cell monolayer remained laminar throughout the 3-hour experiment. Targeted PEGVS microparticles were allowed to bind to activated HUVECs for 5 minutes. We then perfused either the degradation medium or the control medium over the monolayer with bound microparticles for 3 hours (**Figure 5A**). As in the static assay (**Figure 4**), no microparticle degradation was observed during perfusion with the control medium (**Figure 5B**). During perfusion with the degradation medium, PEGVS microparticles degraded, and released nanoparticles were observed to associate with the HUVECs (**Figure 5C**).

**Figure 5.**
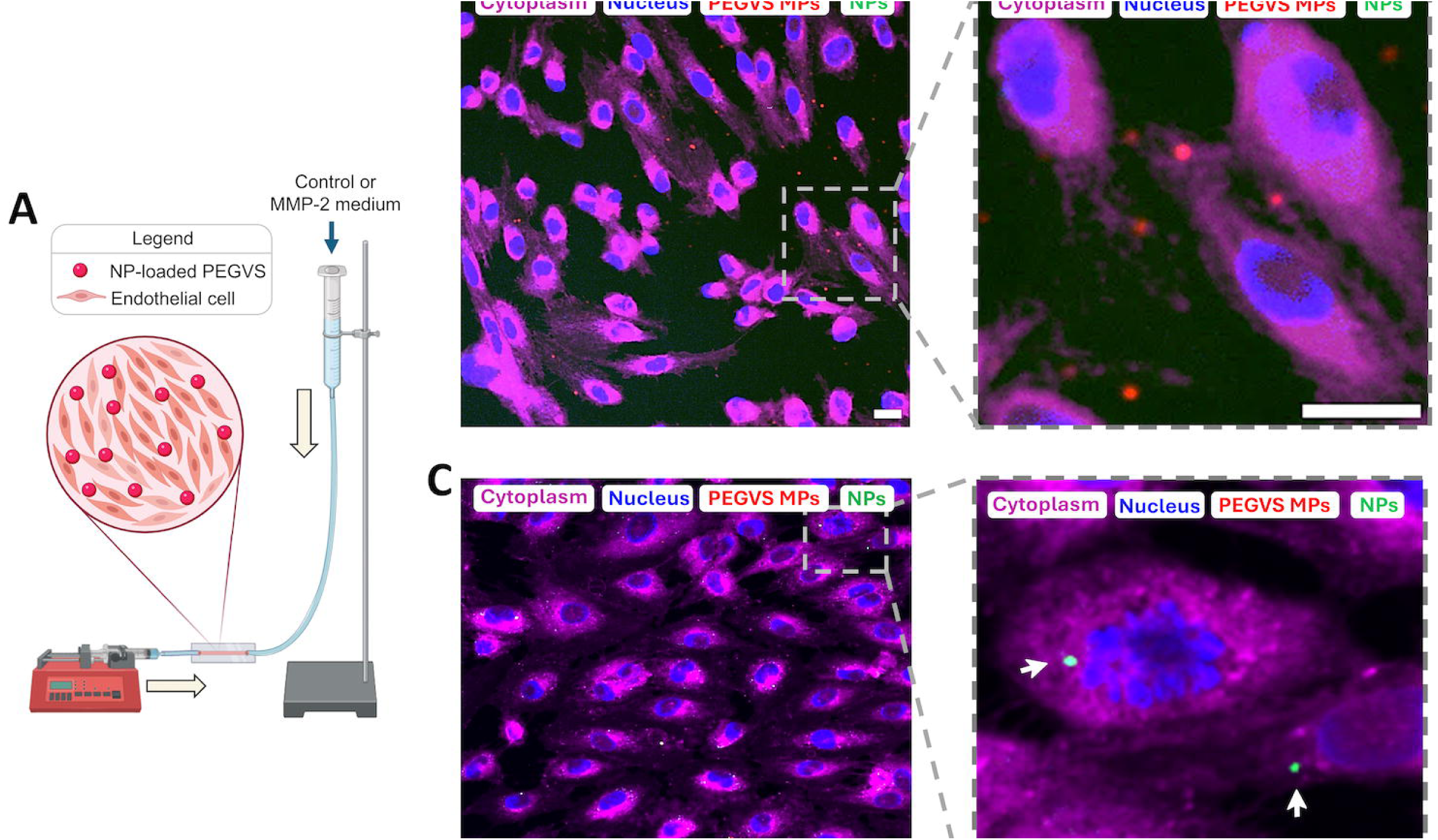
– MMP-2 degradation of composite PEGVS Microparticles for payload release to HUVEC in flow conditions. (**A**) Illustration of a closed loop parallel plate flow chamber setup for evaluating particle degradation in flow. Confocal images of inflamed HUVEC after exposure to targeted composite PEGVS for 5 mins, followed by a 3-hour incubation in (**B**) cell culture media, and (**C**) MMP-2 degradation media. PEGVS particles were labelled with DyLight 550 (red), polystyrene nanoparticles with FITC (green), HUVEC with Cell Mask deep red membrane stain (magenta), and the cell nuclei with DAPI (blue). Released nanoparticles are highlighted with white arrows. Scale bar is 20 µm.

## 4. DISCUSSION

Drug-loaded nanoparticles are often preferred over conventional drug solutions for numerous clinical applications, including controlled release, increased disease specificity, and reduced off-target effects. As such, liposomes and albumin-based, polymeric, and solid lipid nanoparticles have been explored for the treatment of cardiovascular diseases [48], [49], [50], [51], cancer[52], [53], COVID-19[54], [55], multiple sclerosis[51], and diabetes[51], [56], [57], [58], among others. For many of these conditions, inflammatory markers on the vascular wall are potential targets for site specific delivery of intravenously administered nanoparticles. However, despite decades of research, few targeted intravenous nanoparticles formulations have successfully reached clinic use[59]. One possible barrier is the reported limited margination toward the vessel wall. The small size of nanoparticles can limit their contact with the endothelium in blood flow[12], [14], which likely contribute to the low fraction of intravenously administered nanoparticles that reaches target tissues.

Conversely, micron-sized particles can marginate effectively toward the vessel wall, although their larger size limits their passage into surrounding tissues. Here, we designed a microparticle system to improve nanoparticle delivery by carrying nanoparticles to the vascular wall, binding to the inflamed endothelium, and degrading in response to local diseased cues to release the nanoparticle payload at the vascular wall. Although previous work showed that nanoparticle-loaded PEGDA hydrogel microparticles can carry significantly more nanoparticles to inflamed endothelium than free nanoparticles, release of the encapsulated cargo had yet to be demonstrated [11]. In the present study, we fabricated PEGVS hydrogel microparticles that can undergo proteolytic degradation in response to localized pathology. Specifically, these hydrogel microparticles rely on the action of overexpressed MMP-2 for nanoparticle payload release. While there have been recent advancements in the development of degradable microparticles for nanoparticle delivery, many reported formulations are too large for intravenous administration[60], [61], [62]. Our PEGVS hydrogel microparticles had a diameter of approximately 2 µm, within the desired range for vascular delivery. Their deformability may allow them to pass through narrow capillaries more readily than rigid microparticles, potentially reducing the risk of vascular occlusion after intravenous administration.

Overall, we demonstrated pre-clinical proof-of-concept for using PEGVS microparticles to encapsulate nanoparticles and release them at the endothelial surface. We also showed that these microparticles readily bind to inflamed endothelial cells across multiple shear rates, with only negligible particle binding to healthy cells observed. Nanoparticles released during PEGVS microparticle degradation were observed in association with nearby endothelial cells under both static and flow conditions. A limitation of our in vitro experimental set up is that it does not fully capture the complexity of the in vivo environment. Thus, future work will use ApoE -/- mouse model of atherosclerosis to quantify how many released nanoparticles can reach core of atherosclerotic plaques after intravenous administration of the composite microparticles. Overall, the degradable microparticles presented could also be explored for nanoparticle delivery in other diseases where an overexpression of MMP-2 is indicated, including cancer, Alzheimer’s and multiple sclerosis. Nonetheless, additional research will be necessary to determine optimal particle dosage, administration route, bioavailability, and degradation profiles.

## ACKNOWLEDGEMENT

The authors acknowledge financial support from the University of Michigan College of Engineering and technical support from the Michigan Center for Materials Characterization. This work was funded by a National Institute of Health grant (R01 HL145709) and an American Heart Association grant (17GRNT33460130) to O.E.-A.

## Notes

### Competing Interest Statement

The authors have declared no competing interest.

## REFERENCES

[1] Miladi K, Ibraheem D, Iqbal M, Sfar S, Fessi H, Elaissari A., Particles from preformed polymers as carriers for drug delivery. EXCLI J. 2014; 13: 28. PMID: 26417241

[2] Gupta N, Saha S., Polymer-based designer particles as drug carriers: Strategies to construct and modify. ACS Appl Bio Mater. 2025; 8(6): 4432–4466. doi:10.1021/acsabm.5C00041

[3] Waheed I, Ali A, Tabassum H, Khatoon N, Lai WF, Zhou X., Lipid-based nanoparticles as drug delivery carriers for cancer therapy. Front Oncol. 2024; 14: 1296091. doi:10.3389/fonc.2024.1296091

[4] Alshawwa SZ, Kassem AA, Farid RM, Mostafa SK, Labib GS., Nanocarrier drug delivery systems: Characterization, limitations, future perspectives and implementation of artificial intelligence. Pharmaceutics 2022; 14(4): 883. doi:10.3390/pharmaceutics14040883

[5] Hong, L., Li, W., Li, Y., and Yin, S., Nanoparticle-based drug delivery systems targeting cancer cell surfaces. RSC Adv. 2023; 13(31): 21365. doi: 10.1039/d3ra02969g.

[6] Large, D. E., Soucy, J. R., Hebert, J., and Auguste, D. T., Advances in receptor-mediated, tumor-targeted drug delivery. Adv. Ther. 2018; 2(1): 1800091. doi: 10.1002/adtp.201800091.

[7] Parveen S, Bozal SB, Pober JS, Saltzman WM., Nanoparticle-hydrogel composites for precision medicine. Cell Biomaterials 2026: 100372. doi:10.1016/j.celbio.2026.100372

[8] Wang P, Gong J, Xu Y, Xia X., siRNA Nanoparticle delivery strategies and clinical trial advances in tumor therapy. International Journal of Molecular Sciences 2026; 27(7): 3032. doi:10.3390/ijms27073032

[9] Yusuf, A., Almotairy, A. R. Z., Henidi, H., Alshehri, O. Y., and Aldughaim, M. S., Nanoparticles as drug delivery systems: A review of the implication of nanoparticles’ physicochemical properties on responses in biological systems. Polymers, 2023; 15(7): 1596. doi: 10.3390/polym15071596.

[10] Naskar, A., Kilari, S., Baranwal, G., Kane, J., and Misra, S., Nanoparticle-based drug delivery for vascular applications. Bioengineering, 2024: 11 (12); 1222. doi: 10.3390/bioengineering11121222.

[11] Fish MB, Banka AL, Braunreuther M, Fromen CA, Kelley, WJ, Lee J, Adili R. Holinstat M, Eniola-Adefeso, O., Deformable microparticles for shuttling nanoparticles to the vascular wall. Sci Adv. 2021; 7(17): 143–164. doi:10.1126/sciadv.abe0143

[12] Namdee K, Thompson AJ, Charoenphol P, Eniola-Adefeso O., Margination propensity of vascular-targeted spheres from blood flow in a microfluidic model of human microvessels. Langmuir. 2013; 29(8): 2530–2535. doi:10.1021/la304746p

[13] Namdee K, Thompson AJ, Golinski A, Mocherla S, Bouis D, Eniola-Adefeso O., In vivo evaluation of vascular-targeted spheroidal microparticles for imaging and drug delivery application in atherosclerosis. Atherosclerosis. 2014; 237(1): 279–286. doi:10.1016/j.atherosclerosis.2014.09.025

[14] Charoenphol P, Huang RB, Eniola-Adefeso O., Potential role of size and hemodynamics in the efficacy of vascular-targeted spherical drug carriers. Biomaterials. 2010; 31(6): 1392–1402. doi:10.1016/j.biomaterials.2009.11.007

[15] Torrice M., Does Nanomedicine have a delivery problem? ACS Cent Sci. 2016; 2(7): 434. doi:10.1021/acscentsci.6b00190

[16] Chen Q, Yuan L, Chou WC, Cheng Y-H, He, C, Monteiro-Riviere, NA, Riviere JE, Lin Z., Meta-analysis of nanoparticle distribution in tumors and major organs in tumor-bearing mice. ACS Nano. 2023; 17(20): 19810. doi:10.1021/acsnano.3c04037

[17] Chan WCW., Principles of nanoparticle delivery to solid tumors. BME Front. 2023; 4: 0016. doi:10.34133/bmef.0016

[18] Bae YH, Park K., Targeted drug delivery to tumors: Myths, reality and possibility. Journal of Controlled Release. 2011; 153(3): 198–205. doi:10.1016/j.jconrel.2011.06.001

[19] Claesson-Welsh L, Dejana E, McDonald DM., Permeability of the endothelial barrier: identifying and reconciling controversies. Trends Mol Med. 2020; 27(4): 314. doi:10.1016/j.molmed.2020.11.006

[20] Wakasugi R, Suzuki K, Kaneko-Kawano T., Molecular mechanisms regulating vascular endothelial permeability. Int J Mol Sci. 2024; 25(12): 6415. doi:10.3390/ijms25126415

[21] Dou Y, Li C, Li L, Guo J, Zhang J., Bioresponsive drug delivery systems for the treatment of inflammatory diseases. Journal of Controlled Release. 2020; 327: 641. doi:10.1016/j.jconrel.2020.09.008

[22] Tapeinos C, Gao H, Bauleth-Ramos T, Santos HA., Progress in stimuli-responsive biomaterials for treating cardiovascular and cerebrovascular diseases. Small. 2022; 18(36): 2200291. doi:10.1002/smll.202200291

[23] Singh H, Darban Z, Ebrahimi A, Wani AK, Bashir, AM, Avci H, Shahabuddin S, Veettil RM, Banat F, Hassan S., Delivering biomedicines with stimuli-responsive biomaterials. Communications Materials. 2026; 7(1): 122. doi:10.1038/s43246-026-01163-4

[24] Liu D, Yang F, Xiong F, Gu N., The smart drug Delivery system and its clinical potential. Theranostics. 2016; 6(9): 1306. doi:10.7150/thno.14858

[25] Tu Y, Ma X, Chen H, Fan Y, Jiang L, Zhang R, Cheng Z., Molecular imaging of matrix metalloproteinase-2 in atherosclerosis using a smart multifunctional PET/MRI nanoparticle. Int J Nanomedicine. 2022; 17: 6773–6789. doi:10.2147/ijn.s385679

[26] Samah N, Ugusman A, Hamid AA, Sulaiman N, Aminuddin A., Role of matrix metalloproteinase-2 in the development of atherosclerosis among patients with coronary artery disease. Mediators Inflamm. 2023; 2023: 9715114. doi:10.1155/2023/9715114

[27] Murashov IS, Volkov AM, Kazanskaya GM, Kliver EE, Savchenko SV, Klochkova SV, Lushnikova EL., Immunohistochemical phenotypes of stable and unstable occlusive atherosclerotic plaques in coronary arteries. Bulletin of Experimental Biology and Medicine. 2017; 165: 798–802. doi:10.1007/s10517-018-4268-6

[28] Olejarz W, Łacheta D, Kubiak-Tomaszewska G., Matrix metalloproteinases as biomarkers of atherosclerotic plaque instability. Int J Mol Sci. 2020; 21(11): 3946. doi:10.3390/ijms21113946

[29] Murnane MJ, Cai J, Shuja S, McAneny D, Klepeis V, Willett JB., Active MMP-2 effectively identifies the presence of colorectal cancer. International journal of cancer Journal international du cancer. 2009; 125(12): 2893. doi:10.1002/ijc.24682

[30] Reddy RA, Sai Varshini M, Kumar RS., Matrix Metalloproteinase-2 (MMP-2): As an essential factor in cancer progression. Recent Pat Anticancer Drug Discov. 2025; 20(1): 26–44. doi:10.2174/0115748928251754230922095544

[31] Almutairi S, Kalloush HM, Manoon NA, Bardaweel SK. Matrix metalloproteinases inhibitors in cancer treatment: An updated review (2013–2023). Molecules 2023; 28(14): 5567. doi:10.3390/molecules28145567

[32] Langers AMJ, Verspaget HW, Hawinkels LJAC, Kubben FJ GM, Van Duijn WV, Van der Reijden JJ, Hardwick JCH, Hommes DW, Sier CFM., MMP-2 and MMP-9 in normal mucosa are independently associated with outcome of colorectal cancer patients. British Journal of Cancer 2012 106:9. 2012; 106(9): 1495–1498. doi:10.1038/bjc.2012.80

[33] Han L, Sheng B, Zeng Q, Yao W, Jiang Q., Correlation between MMP2 expression in lung cancer tissues and clinical parameters: a retrospective clinical analysis. BMC Pulm Med. 2020; 20(1): 283. doi:10.1186/S12890-020-01317-1

[34] Song Z, Wang J, Su Q, Luan M, Chen X, Xu X., The role of MMP-2 and MMP-9 in the metastasis and development of hypopharyngeal carcinoma. Braz J Otorhinolaryngol. 2021; 87(5): 521–528. doi:10.1016/j.bjorl.2019.10.009

[35] Candelario-Jalil E, Thompson J, Taheri S, Grossetete M, Adair JC, Edmonds E, Prestopnik J, Wills J, Rosenberg GA., Matrix metalloproteinases are associated with increased blood-brain barrier opening in vascular cognitive impairment. Stroke. 2011; 42(5): 1345–1350. doi:10.1161/strokeaha.110.600825

[36] Avolio C, Ruggieri M, Giuliani F, Liuzzi GM, Rosaria Leante R, Riccio P, Livrea P, Trojano M., Serum MMP-2 and MMP-9 are elevated in different multiple sclerosis subtypes. J Neuroimmunol. 2003; 136(1-2): 46–53. doi:10.1016/S0165-5728(03)00006-7

[37] Aksnes M, Capogna E, Vidal-Piñeiro D, Chaudhry FA, Myrstad M, Idland A-V, Halaas N, Dakhil S, Blennow K, Zetterberg H, Walhovd KB, Watne LO, Martin A, Fjell AM.,. Matrix metalloproteinases are associated with brain atrophy in cognitively unimpaired individuals. Neurobiol Aging. 2023; 131: 11–23. doi:10.1016/j.neurobiolaging.2023.05.012

[38] Mlekusch R, Humpel C., Matrix metalloproteinases-2 and -3 are reduced in cerebrospinal fluid with low beta–amyloid1–42 levels. Neurosci Lett. 2009; 466(3): 135. doi:10.1016/j.neulet.2009.09.04

[39] Association WM., World medical association declaration of Helsinki: Ethical principles for medical research involving human subjects. JAMA. 2013; 310(20): 2191–2194. doi:10.1001/jama.2013.281053

[40] Huang RB, Eniola-Adefeso O., Shear stress modulation of IL-1β-induced E-selectin expression in human endothelial cells. PLoS One. 2012; 7(2): e31874. doi:10.1371/journal.pone.0031874

[41] Rightmire GK., An experimental method for determining Poisson’s ratio of elastomers. Journal of Lubrication Technology. 1970; 92(3): 381–386. doi:10.1115/1.3451416

[42] Fennell E, Huyghe JM., Chemically responsive hydrogel deformation mechanics: A review. Molecules 2019; 24(19): 3521. doi:10.3390/molecules24193521

[43] Hendy JM, Mansour MS, Abdel-Megeed A, Al-Oufy A khamis, Salem MZM., Swelling properties of superabsorbent hydrogels based on carboxymethyl cellulose with silica, kaolin, and bentonite particles for agricultural applications. ChemistrySelect. 2025; 10(45): e04489. doi:10.1002/slct.202504489

[44] Fish MB, Fromen CA, Lopez-Cazares G, Golinski AW, Scott TF, Adili R, Holinstat M, Eniola-Adefeso O., Exploring deformable particles in vascular-targeted drug delivery: Softer is only sometimes better. Biomaterials. 2017; 124(16): 169–179. doi:10.1016/j.biomaterials.2017.02.002

[45] Guo D, Li J, Xie G, Wang Y, Luo J., Elastic properties of polystyrene nanospheres evaluated with atomic force microscopy: Size effect and error analysis. Langmuir. 2014; 30(24): 7206–7212. doi:10.1021/la501485e

[46] Rothlein R, Dustin ML, Marlin SD, Springer TA., A human intercellular adhesion molecule (ICAM-1) distinct from LFA-1. The Journal of Immunology. 1986;137(4):1270–1274. doi:10.4049/jimmunol.137.4.1270

[47] Bui TM, Wiesolek HL, Sumagin R., ICAM-1: A master regulator of cellular responses in inflammation, injury resolution, and tumorigenesis. J Leukoc Biol. 2020; 108(3): 787. doi:10.1002/jlb.2mr0220-549r

[48] Tang C, Zhou K, Wu D, Zhu H., Nanoparticles as a novel platform for cardiovascular disease diagnosis and therapy. Int J Nanomedicine. 2024; 19: 8831. doi:10.2147/ijn.s474888

[49] Patel R, Patel D, Dani U, Kuperkar K., Nanoparticle-driven drug delivery system for cardiovascular treatment. J Cardiol. 2026; 87(1): 23–37. doi:10.1016/j.jjcc.2025.06.004

[50] Jha G, Sharma RB, Sridhar S, Hayagreev D, Sinha T, Kaur H, Das A, Bollineni RL., Nanoparticle-based therapies for cardiovascular diseases: A Literature Review of Recent Advances and Clinical Potential. Cureus. 2024; 16(10): e72808. doi:10.7759/cureus.72808

[51] Zhang L, Gu FX, Chan JM, Wang AZ, Langer RS, Farokhzad OC., Nanoparticles in medicine: Therapeutic applications and developments. Clin Pharmacol Ther. 2008; 83(5): 761–769. doi:10.1038/sj.clpt.6100400

[52] Thi TTH, Suys EJA, Lee JS, Nguyen DH, Park KD, Truong NP. Lipid-Based Nanoparticles in the Clinic and Clinical Trials: From Cancer Nanomedicine to COVID-19 Vaccines. Vaccines (Basel). 2021; 9(4): 359. doi:10.3390/vaccines9040359

[53] Cucinotto I, Fiorillo L, Gualtieri S, Arbitrio M, Ciliberto D, Staropoli N, Grimaldi A, Luce A, Tassone P, Caraglia M, Tagliaferri P., Nanoparticle albumin bound paclitaxel in the treatment of human cancer: Nanodelivery reaches prime-time? J Drug Deliv. 2013; 2013: 905091. doi:10.1155/2013/905091

[54] Rauf A, Abu-Izneid T, Khalil AA, Hafeez N, Olatunde A, Rahman M, Semwal P, Al-Awthan YS, Bahattab OS, Khan IN, Khan MA, Sharma R., Nanoparticles in clinical trials of COVID-19: An update. International Journal of Surgery. 2022; 104: 106818. doi:10.1016/j.ijsu.2022.106818

[55] Skwarek A, Gąsecka A, Jaguszewski MJ, Szarpak Ł, Dzieciątkowski T, Filipiak KJ., Nanoparticles: a breakthrough in COVID-19 prevention, diagnosis and treatment. Arch Med Sci. 2021; 19(5): 1410. doi:10.5114/aoms/142103

[56] Yadav K., Nanotechnology in diabetes Management: Revolutionizing treatment and diagnostics. J Mol Liq. 2024; 414: 126117. doi:10.1016/j.molliq.2024.126117

[57] Andreadi A, Lodeserto P, Todaro F, Meloni M, Romano M, Minasi A, Bellia A, Lauro D., Nanomedicine in the treatment of diabetes. Int J Mol Sci. 2024; 25(13): 7028. doi:10.3390/ijms25137028

[58] Disanto RM, Subramanian V, Gu Z., Recent advances in nanotechnology for diabetes treatment. Wiley Interdiscip Rev Nanomed Nanobiotechnol. 2015; 7(4): 548. doi:10.1002/wnan.1329

[59] Sheffey V V, Siew EB, Tanner EEL, Eniola-Adefeso O., PLGA’s plight and the role of stealth surface modification strategies in its use for intravenous particulate drug delivery. Adv Healthc Mater. 2022; 11(8): 2101536. doi:10.1002/adhm.202101536

[60] Ryu S, Park S, Lee HY, Lee H, Cho CW, Baek JS., Biodegradable nanoparticles-loaded PLGA microcapsule for the enhanced encapsulation efficiency and controlled release of hydrophilic drug. International Journal of Molecular Sciences. 2021; 22(6): 2792. doi:10.3390/ijms22062792

[61] Alcalá-Alcalá S, Urbán-Morlán Z, Aguilar-Rosas I, Quintanar-Guerrero D., A biodegradable polymeric system for peptide–protein delivery assembled with porous microspheres and nanoparticles, using an adsorption/infiltration process. Int J Nanomedicine. 2013; 8: 2141. doi:10.2147/ijn.s44482

[62] Lengyel M, Kállai-Szabó N, Antal V, Laki AJ, Antal I., Microparticles, Microspheres, and Microcapsules for Advanced Drug Delivery. Scientia Pharmaceutica. 2019; 87(3): 20. doi:10.3390/scipharm87030020

