## Supplemental File for "ENZYME-RESPONSIVE MICROPARTICLES FOR NEAR-VASCULAR WALL DELIVERY OF NANOPARTICLES"

* Corresponding author. Email: lolaea@uic.edu

**The file includes:**

Figs. S1 to S5

Legend for Movie S1

**Other Supplementary Material for this manuscript includes the following:**

Movie S1

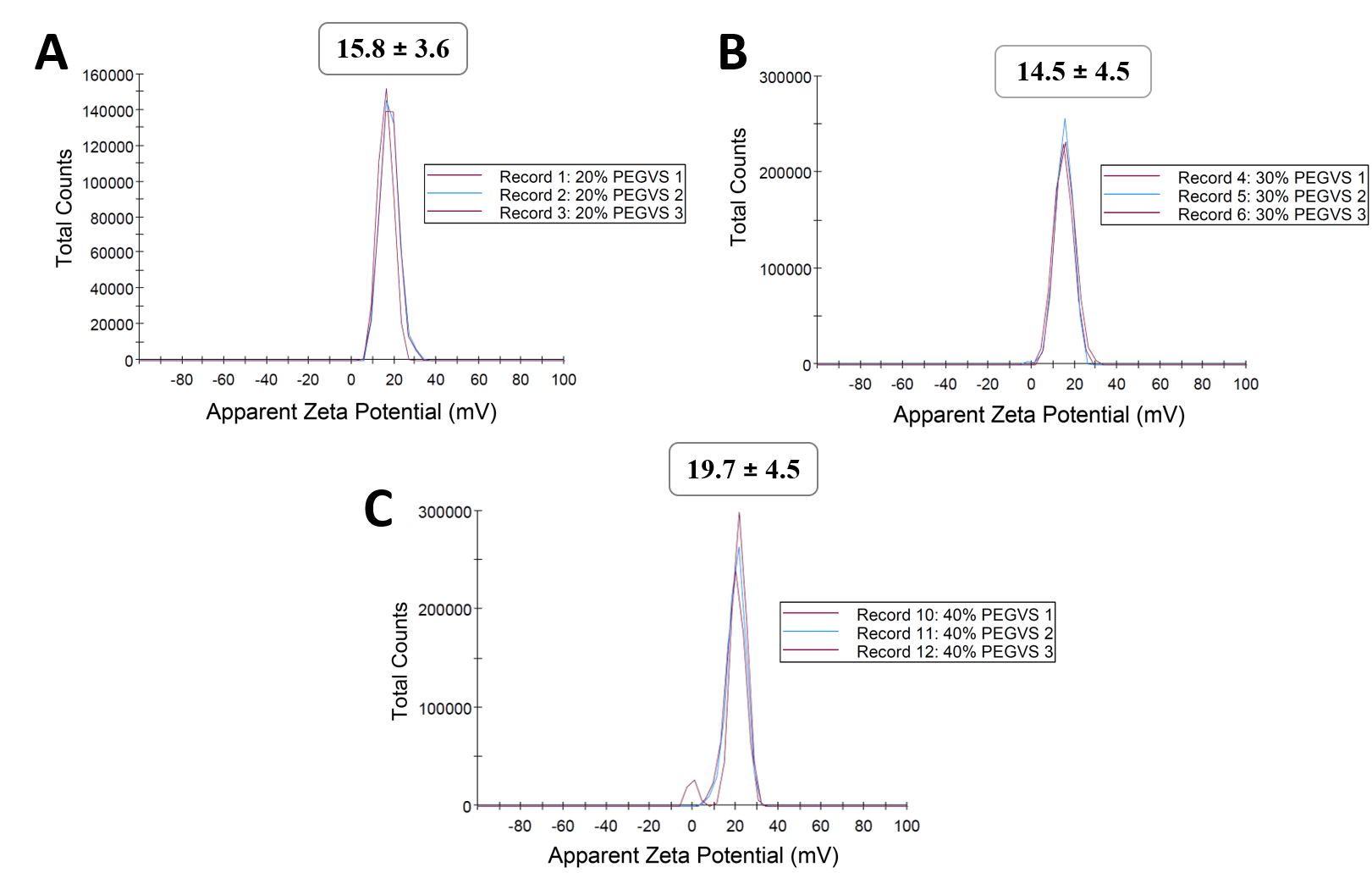

**Figure S1 - Zeta Potentials of PEGVS Hydrogels.** Zeta potential of (**A**) 20% PEGVS particles, (**B**) 30% PEGVS particles, and (**C**) 40% PEGVS particles.

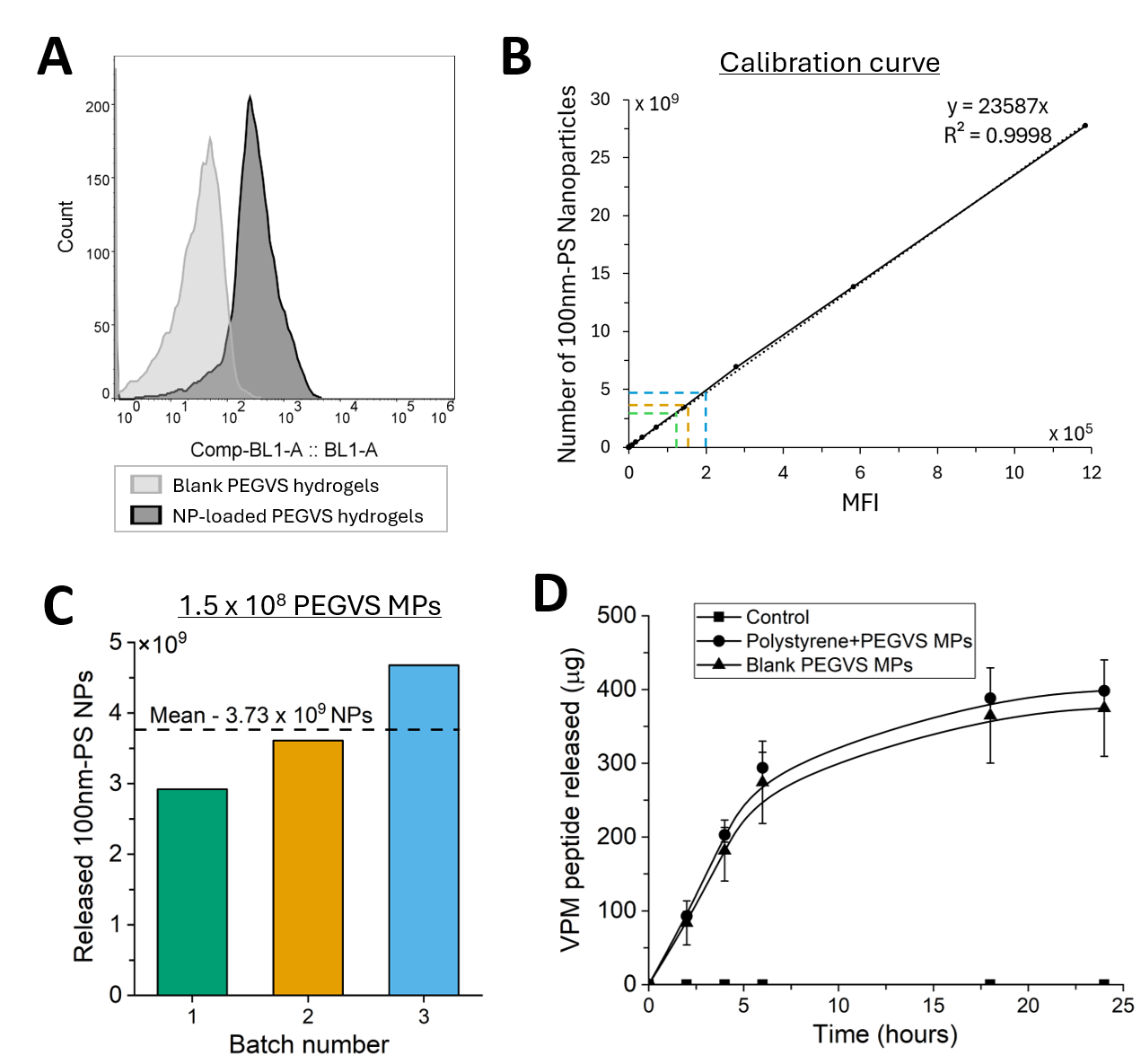

**Figure S2 – Characterization of nanoparticle-loaded PEGVS microparticles 100nm polystyrene-loaded PEGVS MPs.** (**A**) Flow cytometry indicates a positive signal for FITC-labelled 100nm polystyrene NPs present within the matrices of composite 2µm PEGVS MPs, while blank PEGVS hydrogels did not. (**B-C**) Determination of NP loading by PEGVS NPs. 1 x 10^8^ NP-loaded PEGVS MPs were degraded for 24 hours by 500 µl of 40 nM MMP-2 and the released NPs were analyzed. On average, 25 nanoparticles were loaded per PEGVS microparticle. (**D**) Degradation of blank and NP-loaded PEGVS MPs by 20 nM MMP-2. The control group did not contain MMP-2 enzymes.

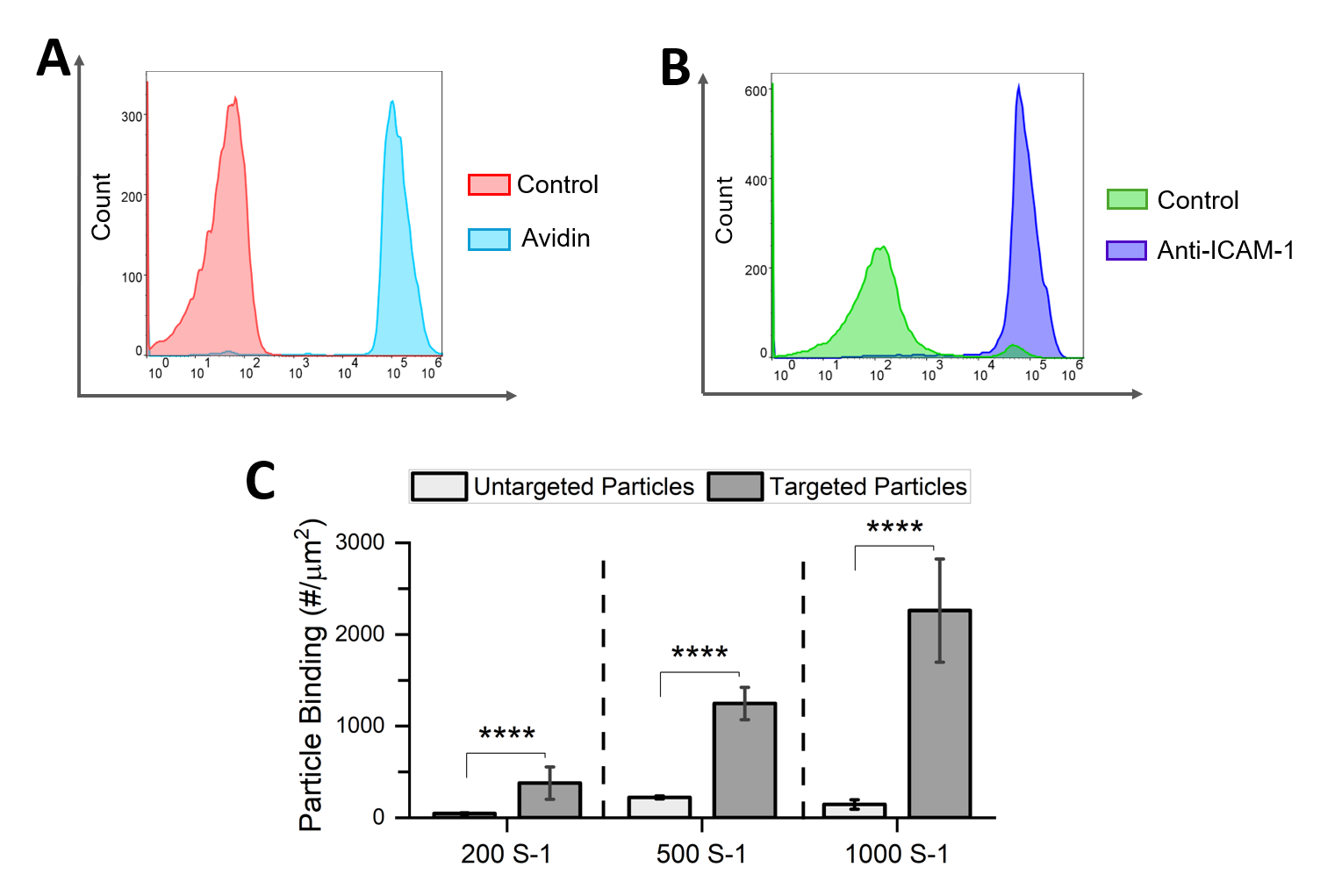

**Figure S3 - Surface Functionalization of PEGVS Particles with Targeting Ligands.** Shift in peak for PEGVS NP-loaded MPs that were conjugated with (**A**) Avidin and (**B**) anti-ICAM-1. (**C**) Composite PEGVS microparticle binding to inflamed HUVEC in flow at different shear rates. N = 3 individual donors, where (****) represents p < 0.0001. The p values were determined using one-way ANOVA with Fisher’s LSD posttest. Error bars represent standard deviation

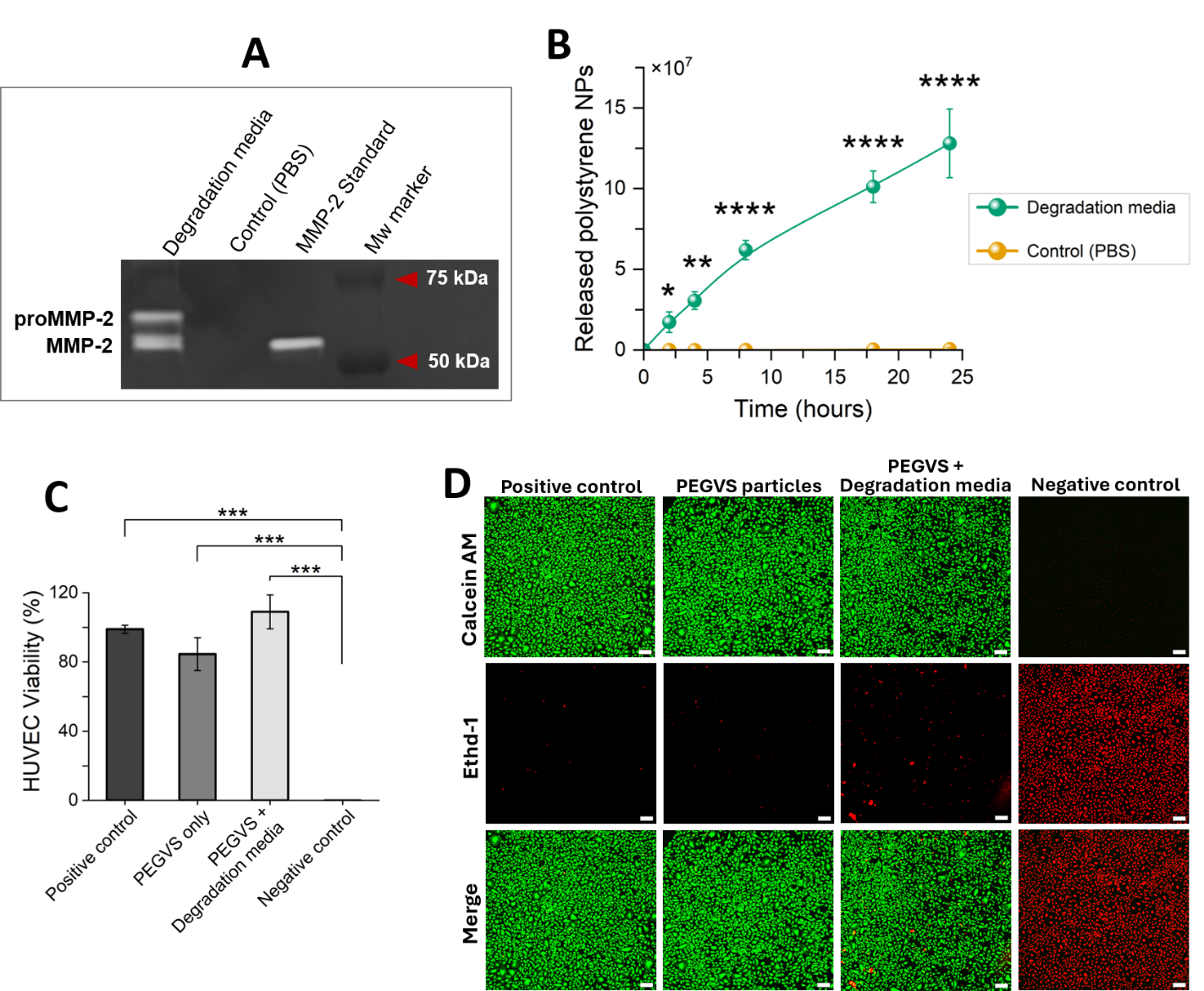

**Figure S4 - Effects of PEGVS Microparticles and MMP-2 Degradation Media on HUVEC Viability.** (**A**) Representative gelatin zymogram of degradation media. (**B**) Composite PEGVS microparticles were incubated in concentrated conditioned media or PBS at 37 ℃ at a concentration of 5 x 10^7^ particles/mL, and degradation was quantified by nanoparticle release. (**C**) HUVEC viability after treatment with composite PEGVS microparticles and degradation media for 4 hours. Cell viability was quantified after Live/Dead staining with 0.4 μM Calcein AM and 1.6 µM ethidium homodimer-l (EthD-1). (**D**) Representative confocal images of HUVEC after Live/Dead staining. Scale bar is 200 µm. N = 3 technical replicates where (*) represents p < 0.05; (**) indicates p < 0.01; (***) indicates p < 0.001; and (****) indicates p < 0.0001. Significance was determined using a one-way ANOVA with Fisher’s LSD posttest.  Error bars represent standard deviation.

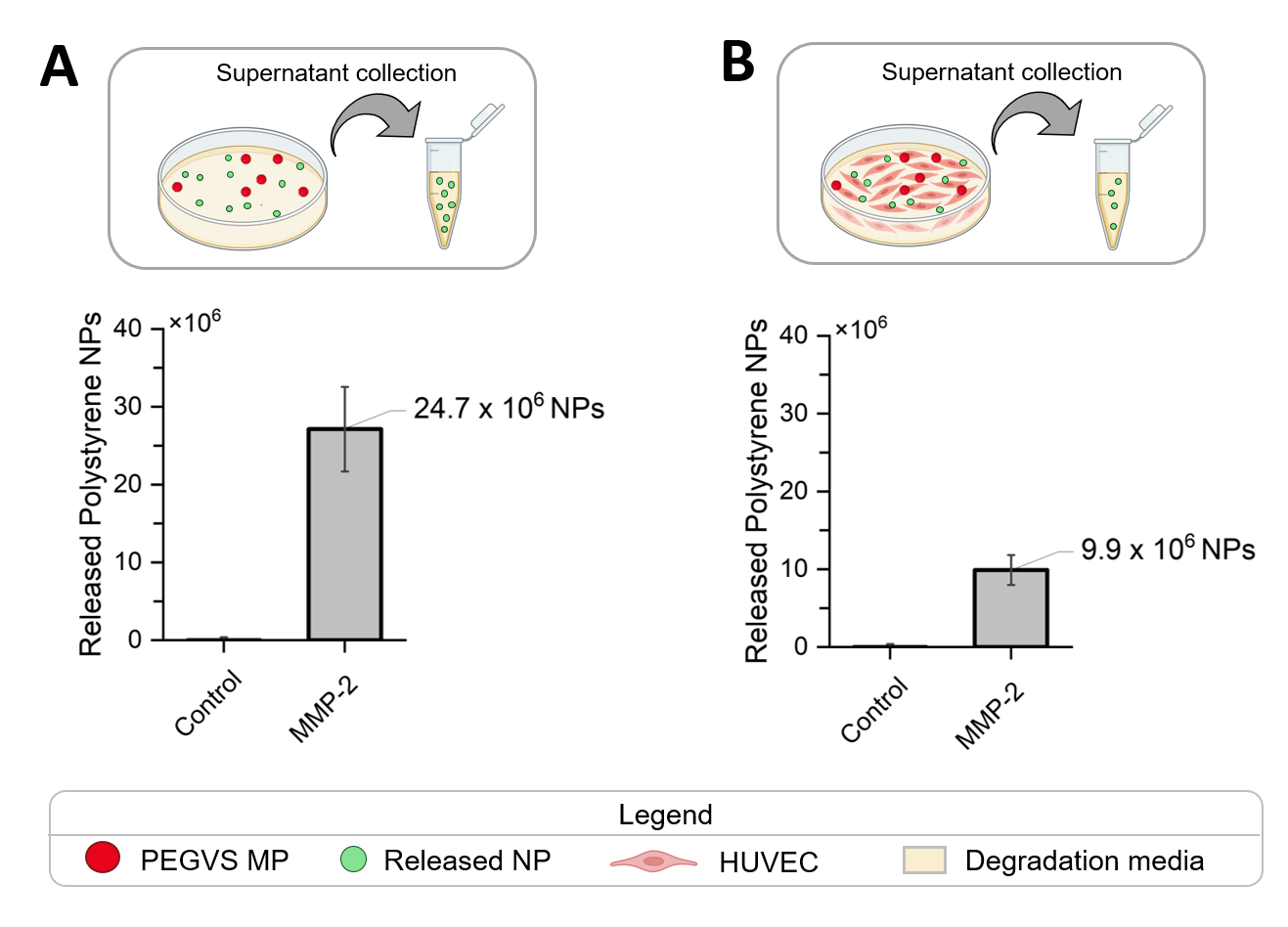

**Figure S5 – Quantification of Nanoparticle (NP) release and attachment to HUVEC during PEGVS Microparticle (MP) degradation.** The number of nanoparticles present in the supernatant was measured after NP-loaded PEGVS MPs were exposed to MMP-2-rich media for 3 hours (**A**) in the absence of HUVEC and (**B**) in the presence of HUVEC. N = 3 technical replicates. Error bars represent standard deviation.

**Movie S1**

COMSOL simulation of fluid flow over HUVEC during composite PEGVS microparticle degradation. Data captures one cycle of flow comprising 5 minutes (300 seconds) flow in the forward direction, followed by 5 minutes (300 seconds) in the reverse direction.
